# A shared DNA damage response but divergent hormone and oxidative stress regulation of the MRN complex genes in *Physcomitrium patens*

**DOI:** 10.64898/2026.12.07.772145

**Authors:** Arup Das, Sudipta Ray

**Affiliations:** School of Molecular Science, University of Western Australia, Perth, WA, 6009, Australia; Plant Functional Genomics Laboratory, Department of Botany, University of Calcutta, 35 Ballygunge Circular Road, Kolkata-700019, West Bengal, India

**Author notes:** **Address for correspondence:** Dr. Sudipta Ray, Plant Functional Genomics Laboratory, Department of Botany, University of Calcutta, 35 Ballygunge Circular Road, Kolkata-700019, West Bengal, India. **E-mail address:** Arup Das,; Sudipta Ray.

**Keywords:** MRN complex, *Physcomitrium patens*, DNA damage response, transcriptional regulation, oxidative stress, plant hormones

## Abstract

The MRN complex (MRE11–RAD50–NBS1) detects and processes DNA double-strand breaks. MRE11 and RAD50 form a conserved nuclease–ATPase core, whereas NBS1 is found only in eukaryotes; however, how plants regulate the genes encoding the complex, and whether they respond to stress as a unit, remains unclear. We measured transcript levels of *PpMRE11*, *PpRAD50* and *PpNBS1* in the moss *Physcomitrium patens*, a bryophyte with highly efficient homologous recombination, after treatment with the genotoxic agents zeocin and mitomycin C (MMC), or after dehydration, heat, cold, methyl viologen, abscisic acid, salicylic acid or methyl jasmonate. Zeocin and MMC induced all three genes, peaking at 6 h and returning to basal levels after agent removal; cold also induced all three. Beyond this shared core response, the genes displayed distinct expression patterns. PpNBS1 was most strongly induced by methyl viologen and remained modestly elevated 24 h after MMC removal. *PpMRE11* and *PpRAD50* were selectively induced by salicylic acid and methyl jasmonate, to which *PpNBS1* did not respond. Abscisic acid induced all three genes, with *PpNBS1* responding to a lesser extent. The number of putative cis-elements in the promoters did not predict response size across conditions. We propose a working model in which a shared DNA damage-responsive core is combined with gene-specific hormone and oxidative inputs, consistent with NBS1 being the eukaryote-specific regulatory subunit of a conserved core.

## 1. Introduction

The MRN complex, made of MRE11, RAD50 and NBS1, is central to the repair of DNA double-strand breaks (DSBs), meiotic recombination and activation of DNA damage checkpoints across eukaryotes (Stracker & Petrini, 2011). In plants, it is needed to maintain genome integrity under environmental stresses that damage DNA, including oxidative stress, temperature extremes and genotoxic agents (Waterworth et al., 2011). Despite this, how the genes encoding the complex are regulated at the transcriptional level, and how that regulation connects to wider stress signalling, remains poorly understood.

The three subunits differ in their evolutionary origins and functional roles. MRE11 and RAD50 are conserved across all three domains of life and are even found in some viruses such as bacteriophage T4 (Herdendorf et al., 2011), whereas NBS1 is found only in eukaryotes. MRE11 is the nuclease that forms the enzymatic centre of the complex and contributes to DSB recognition, end resection and repair pathway choice (Shibata et al., 2014; Syed & Tainer, 2018). RAD50 is an ATPase whose coiled coils and zinc hook tether and align DNA ends (Hopfner et al., 2002; Deshpande et al., 2014). NBS1 has no enzymatic activity of its own but recruits the complex to breaks and links it to the ATM checkpoint kinase (Lee & Paull, 2005; Williams et al., 2009). The complex therefore combines an ancient catalytic core with a eukaryote-specific regulatory subunit. This raises the question of whether the genes encoding them are controlled as a single unit or whether the core and the regulatory subunit receive different inputs.

*Physcomitrium patens* (formerly *Physcomitrella patens*) is a suitable system to address this. It was the first bryophyte genome to be sequenced, tolerates environmental stress well, and shows unusually efficient homologous recombination (Frank et al., 2005; Rensing et al., 2008; Naramoto et al., 2022). As a member of a lineage that diverged early from vascular plants (Qiu et al., 2006), it also informs how DNA damage responses were assembled in land plants. Its upstream signalling differs from that of Arabidopsis, with ATR rather than ATM dominating the transcriptional response to double-strand breaks (Martens et al., 2020), and the plant-specific regulator SOG1 already operates in this moss, indicating that plant-type DNA damage responses arose before vascular plants (Sakamoto et al., 2021). We have previously shown that PpNBS1 protects against oxidative damage (Das et al., 2022, 2025), which makes a comparison of the regulation of the three genes under oxidative and other stresses particularly informative.

We investigated whether *PpMRE11*, *PpRAD50* and *PpNBS1* exhibit coordinated transcriptional responses to stress. We measured their transcript levels in gametophyte and protonema tissue and after genotoxic, abiotic, oxidative and hormonal treatments, followed their return to baseline after removal of DNA-damaging agents, and examined the cis-elements in their upstream regions. We find a shared response to DNA damage that is separate from gene-specific hormone and oxidative inputs, which we use to propose a working model of how the MRN genes are regulated in an early-diverging land plant.

## 2. Materials and methods

### 2.1 Plant material

The moss *Physcomitrium patens* strain Gransden was grown on BCDAT medium (Supplementary Table S1) with 0.8% (w/v) agar at 22 °C, 70% relative humidity and a 16 h photoperiod at 100 μmol m^−2^ s^−1^. Protonemal cultures were grown on cellophane-overlaid BCDAT plates under the same conditions. Gametophytes were used at 14 days old.

### 2.2 Genotoxic stress and recovery

Gametophytes in liquid BCDAT medium were treated with sub-lethal concentrations of zeocin (0.5 μg ml^−1^), which induces DNA double-strand breaks, or mitomycin C (MMC, 1 μg ml^−1^), which induces interstrand crosslinks. Samples were collected at 1, 3, 6, 12 and 24 h. For the recovery experiment, the tissue was washed several times with water after 6 h of treatment and transferred to fresh BCDAT medium, and samples were collected at 12, 18, 24 and 30 h from the start of treatment (6, 12, 18 and 24 h after the wash; Figure 1f). Untreated tissue at time zero served as the reference.

**Figure 1.**
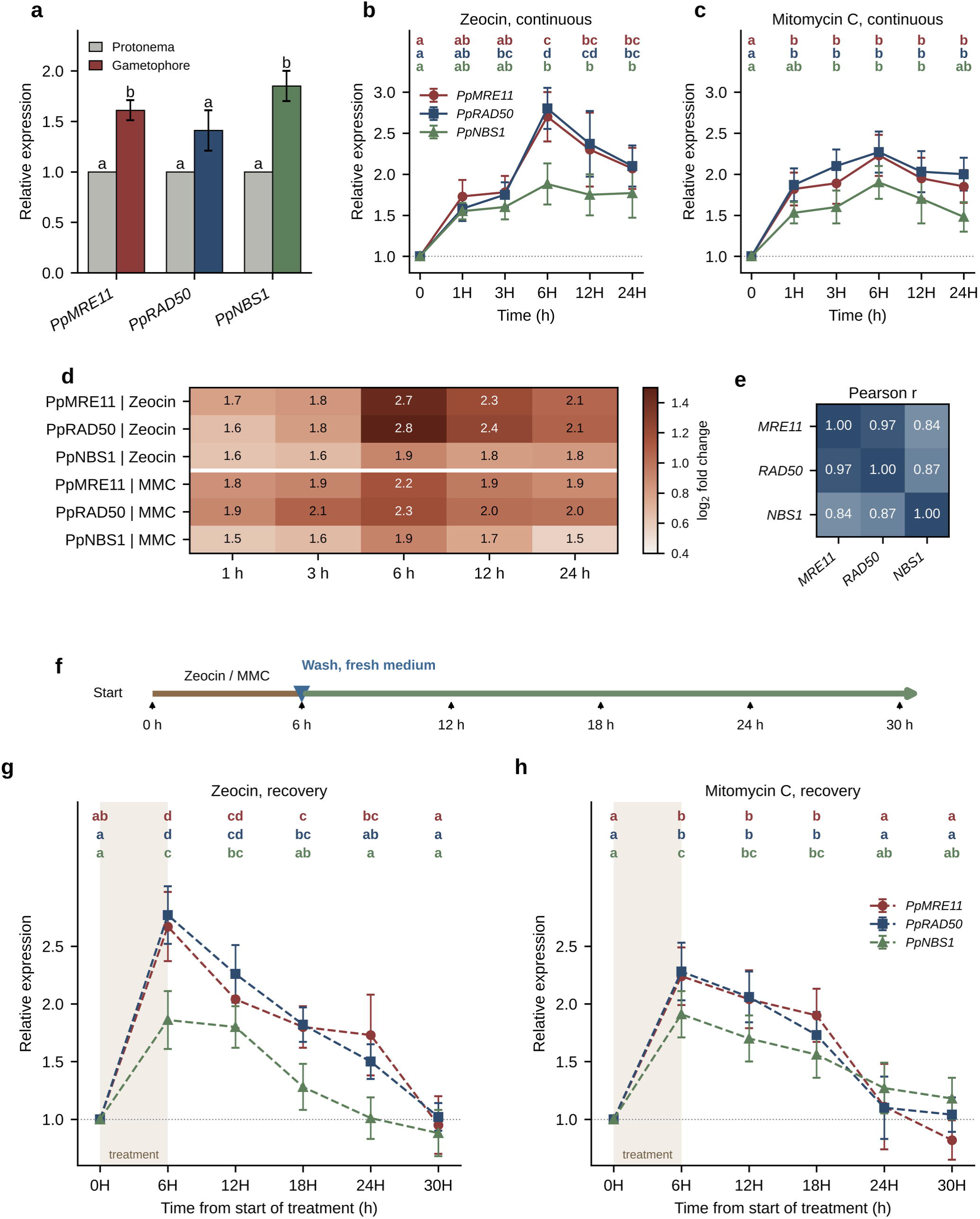
The MRN genes share a reversible response to genotoxic stress. (a) Transcript levels of *PpMRE11*, *PpRAD50* and *PpNBS1* in gametophytes relative to protonema. (b, c) Time course of expression during continuous exposure to zeocin (b) or mitomycin C (c), relative to untreated tissue at 0 h. (d) Fold change of each gene at each time point under both agents; numbers are fold changes, and colour is log fold change. (e) Pearson correlation between genes across all induction and recovery time points. (f) Design of the recovery experiment: tissue was treated for 6 h, washed and returned to fresh medium, and sampled up to 30 h from the start of treatment. (g, h) Expression after zeocin (g) or mitomycin C (h) removal; shaded area, treatment period. Values are means ± SD of three biological replicates. In (a–c, g, h), letters above the data compare time points within each gene (one-way ANOVA, Tukey’s HSD, P < 0.05); one letter row per gene, in gene colours. Reference genes: *CAP-50* (b, c, g, h).

### 2.3 Abiotic, oxidative and hormone treatments

For dehydration, gametophytes were placed in open Petri dishes in a desiccator at 22 °C over saturated NaCl, which gives about 70% relative humidity (Young, 1967; Das et al., 2022). For heat, gametophytes were exposed to 54 °C, and for cold, they were kept at 4 °C. Oxidative stress was applied by adding 100 μM methyl viologen to the growth medium. For hormone treatments, liquid BCDAT medium containing gametophytes was supplemented with 10 μM abscisic acid, salicylic acid or methyl jasmonate, and the cultures were shaken gently at room temperature. Untreated tissue in identical liquid medium without hormone served as the reference. Abiotic, oxidative and hormone samples were collected at 0, 6, 12 and 24 h.

### 2.4 RNA isolation, cDNA synthesis and RT-qPCR

Total RNA was extracted with the Qiagen RNeasy Plant Mini Kit according to the manufacturer’s instructions. cDNA was synthesised from 1 μg total RNA with the Promega GoScript Reverse Transcriptase kit and oligo(dT) primers. Real-time PCR was run on a Bio-Rad CFX system with iTaq Universal SYBR Green Supermix (95 °C for 2 min, then 40 cycles of 95 °C for 10 s and 60 °C for 20 s), and melting-curve analysis confirmed a single product. Primers were designed with Primer3 (Supplementary Table S2). Expression was normalised to *ACTIN*, except in the genotoxic stress experiments, where *CAP-50* (clathrin adapter complex subunit) was the reference gene. Relative expression was calculated with the 2^−ΔΔCT^ method (Schmittgen & Livak, 2008) relative to the untreated reference. Each experiment had three biological and three technical replicates.

### 2.5 Promoter analysis

The 2 kb sequences upstream of the start codon of *PpMRE11*, *PpRAD50* and *PpNBS1* were retrieved from NCBI. Putative cis-acting elements and their frequencies were identified with the PLACE database and grouped by functional annotation with a custom Python script.

### 2.6 Statistical analysis

Values are means ± SD of three biological replicates. Differences among time points within each gene were tested by one-way ANOVA followed by Tukey’s HSD test (P < 0.05) and are shown as compact letters in which the lowest-mean group is “a” and groups sharing a letter do not differ. To summarise the genotoxic response, the peak response of each gene was taken as the maximum mean fold change over the sampled time points (Figure 5). Relationships among genes were assessed by Pearson correlation of log fold changes across conditions, with 95% confidence intervals from the Fisher z-transformation, and by Spearman rank correlation. Association between the number of promoter elements and the peak response was tested by Spearman correlation across gene × treatment pairs, with a bootstrap 95% confidence interval (5,000 resamples). Conditions within a treatment series share time points and are not independent, so correlations are descriptive. Analyses were carried out in GraphPad Prism 8.0 and Python (SciPy).

## 3. Results

### 3.1 The MRN genes are more highly expressed in gametophytes than in protonema

All three MRN genes had higher transcript levels in gametophytes than in protonema (Figure 1a). *PpMRE11* transcripts were 1.61-fold higher in gametophytes, and *PpRAD50* and *PpNBS1* were 1.41- and 1.85-fold higher, respectively.

### 3.2 Genotoxic agents induce all three genes with a shared time course

We exposed gametophytes to zeocin, which induces double-strand breaks, or to mitomycin C (MMC), which induces interstrand crosslinks. Both agents increased the transcript levels of all three genes, with a maximum at 6 h (Figure 1b, c). After 6 h of zeocin, *PpMRE11*, *PpRAD50* and *PpNBS1* were induced 2.7-, 2.8- and 1.9-fold. After 6 h of MMC, the corresponding values were 2.1-, 2.2- and 1.8-fold. Expression stayed above baseline at 12 and 24 h, and *PpNBS1* was consistently the lowest of the three. The combined fold-change map (Figure 1d) shows the same shape for both agents. Across all induction and recovery time points, *PpMRE11* and *PpRAD50* profiles were almost identical (r = 0.97), and *PpNBS1* followed them less closely (r = 0.84 and 0.87; Figure 1e).

### 3.3 Transcript levels return to baseline after the agent is removed

To follow recovery, we washed the tissue after 6 h of treatment and sampled for a further 24 h (Figure 1f). Transcript levels of all three genes declined gradually (Figure 1g, h). After zeocin, *PpMRE11* and *PpRAD50* returned to basal levels within 24 h of removal, while *PpNBS1* did so within 18 h. After MMC, *PpMRE11* and *PpRAD50* also returned to basal levels within 24 h, but *PpNBS1* transcripts remained 1.2-fold above untreated tissue even 24 h after removal.

### 3.4 Cold induces all three genes; heat and dehydration have little effect

We next tested abiotic stresses (Figure 2a–c). Under dehydration, *PpMRE11* did not change significantly, and *PpRAD50* and *PpNBS1* reached at most 1.2- and 1.3-fold at 24 h. Heat raised *PpMRE11* and *PpRAD50* modestly, to 1.41- and 1.46-fold at 24 h, with little change in *PpNBS1*. Cold gradually induced all three genes to 2.5-fold (*PpMRE11*), 2.2-fold (*PpRAD50*) and 2.0-fold (*PpNBS1*) after 24 h.

**Figure 2.**
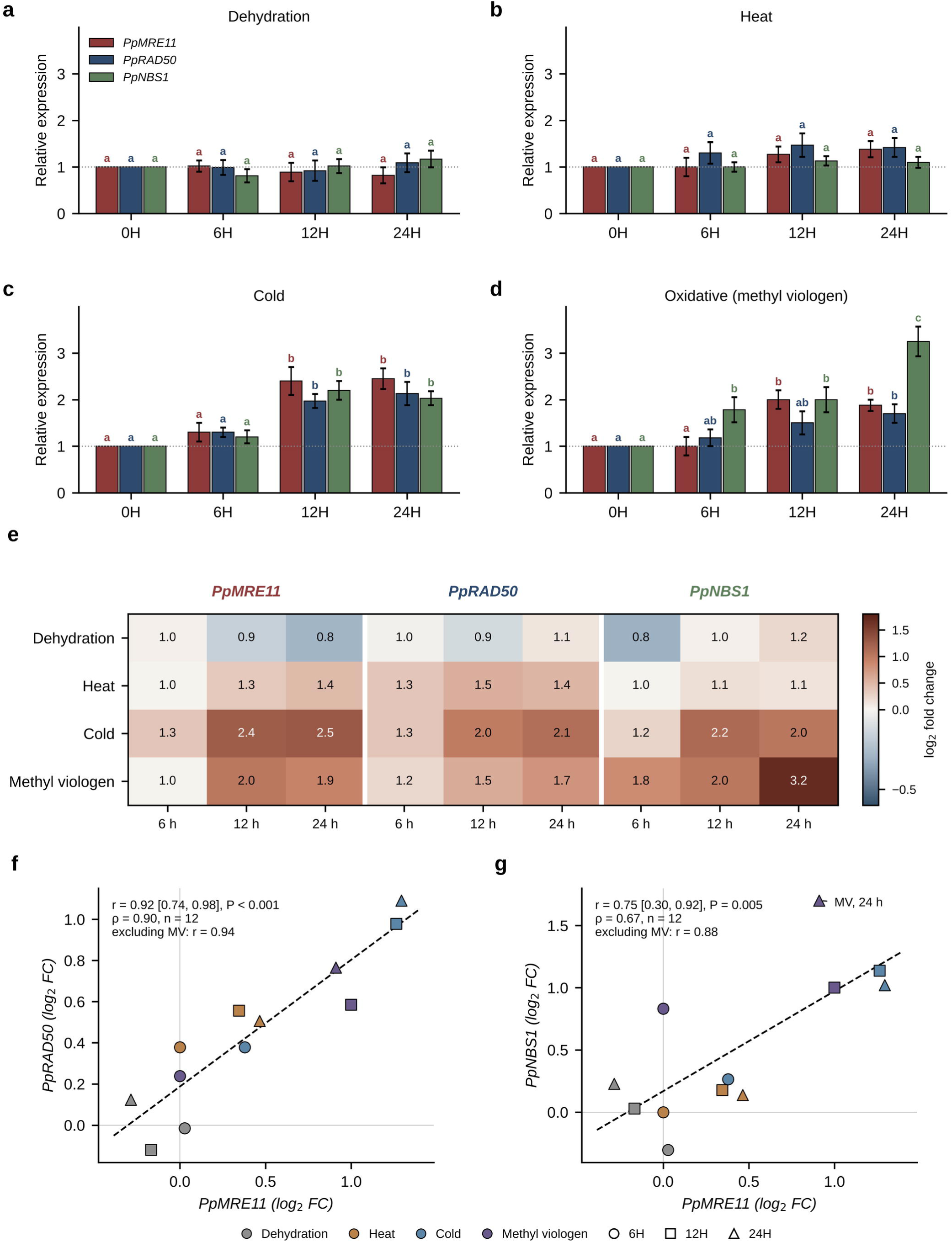
Cold induces all three MRN genes, whereas oxidative stress separates *PpNBS1*. (a–d) Expression after dehydration (a), heat (b), cold (c) or methyl viologen (d) at 0, 6, 12 and 24 h, relative to untreated tissue. Bars are means ± SD of three biological replicates; letters compare time points within each gene (Tukey’s HSD, P < 0.05). (e) Fold change of each gene under each stress and time (numbers, fold change; colour, log fold change, same scale as Figure 3d). (f, g) Correlation of log fold change between *PpMRE11* and *PpRAD50* (f) and between *PpMRE11* and *PpNBS1* (g) across the 12 stress × time conditions. Dashed line, linear fit; r, Pearson correlation with 95% confidence interval; ρ, Spearman correlation. The value in (g) excluding methyl viologen is given in the panel. Conditions within a stress share time points, so correlations are descriptive. Reference gene: *ACTIN*.

### 3.5 Oxidative stress separates PpNBS1 from PpMRE11 and PpRAD50

Methyl viologen, which generates reactive oxygen species by redox cycling, induced all three genes but most strongly *PpNBS1*, which reached 3.1-fold at 24 h and was already elevated at 6 h (Figure 2d). *PpMRE11* increased 2.0-fold at 12 h and 1.9-fold at 24 h, and *PpRAD50* increased 1.7-fold at 24 h. When we compared all abiotic and oxidative conditions (four stresses at 6, 12 and 24 h), *PpMRE11* and *PpRAD50* responded in step (Pearson r = 0.92, 95% CI [0.74, 0.98]), whereas *PpNBS1* matched *PpMRE11* less well (r = 0.75, 95% CI [0.30, 0.92]; Figure 2f, g). Excluding methyl viologen raised the *PpMRE11*–*PpNBS1* correlation to r = 0.88, indicating that the oxidative treatment accounts for much of the divergence.

### 3.6 Salicylic acid and methyl jasmonate induce PpMRE11 and PpRAD50 but not PpNBS1

ABA increased the transcript levels of all three genes (Figure 3a, d). *PpMRE11* peaked at 3.3-fold at 12 h and stayed 2.5-fold above control at 24 h. *PpRAD50* reached 2.9-fold at both 12 and 24 h. *PpNBS1* rose only 1.9-fold at 24 h. Salicylic acid gave a sharp early peak in *PpMRE11* (7.1-fold) and *PpRAD50* (4.2-fold) at 6 h that declined afterwards (Figure 3b), whereas *PpNBS1* showed no significant change. MeJA produced a late response, with maximum increases at 24 h of 5.2-fold in *PpMRE11* and [2.4]-fold in *PpRAD50*, while *PpNBS1* remained largely unchanged (Figure 3c). Across the nine hormone and time conditions, *PpMRE11* and *PpRAD50* were almost perfectly correlated (r = 0.97, 95% CI [0.88, 0.99]), but *PpNBS1* showed no relationship with *PpMRE11* (r = −0.18, 95% CI [−0.75, 0.55]; Figure 3e, f).

**Figure 3.**
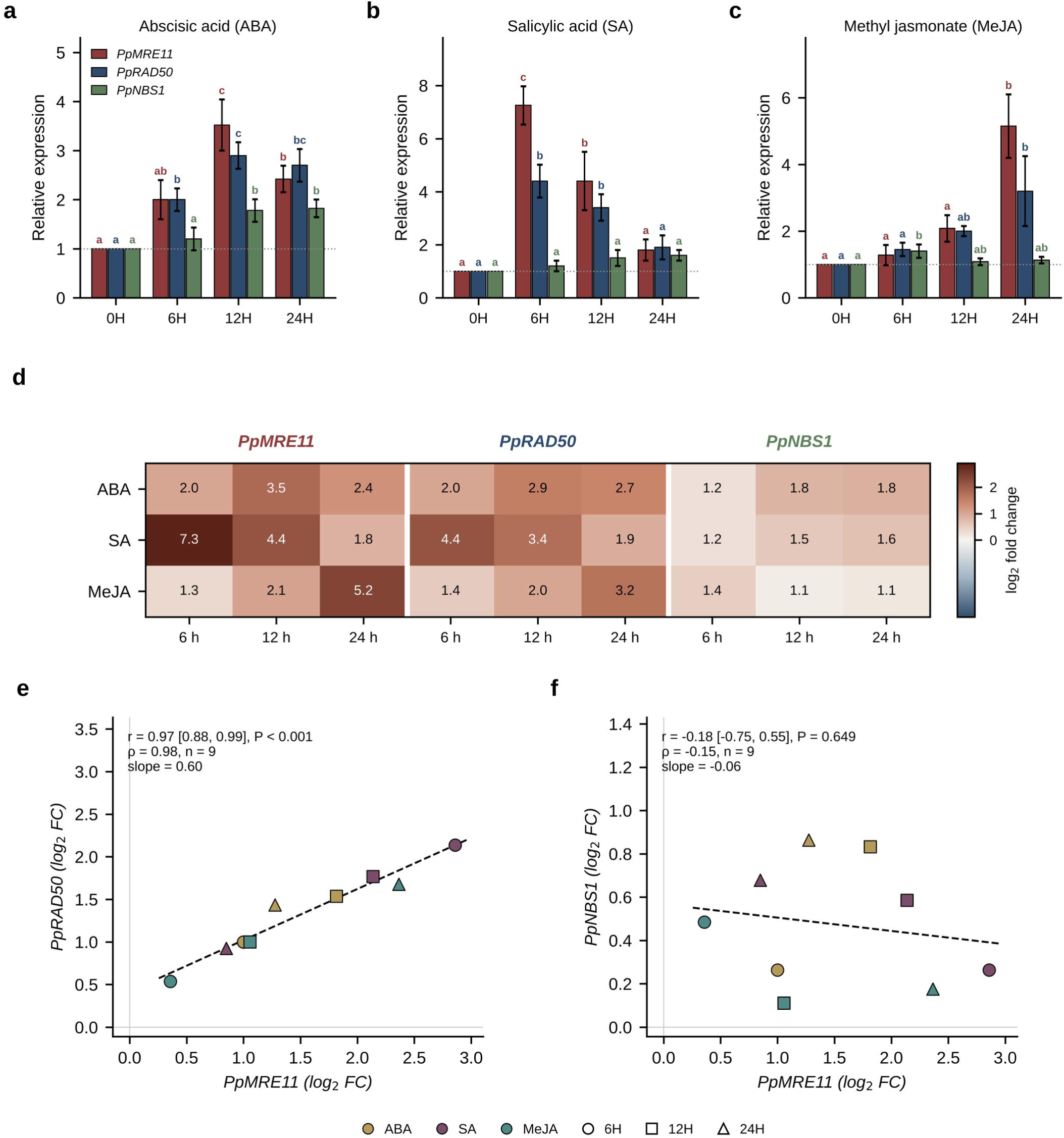
Salicylic acid and methyl jasmonate induce *PpMRE11* and *PpRAD50* but not *PpNBS1*. (a–c) Expression after treatment with 10 μM abscisic acid (a), salicylic acid (b) or methyl jasmonate (c) at 0, 6, 12 and 24 h, relative to untreated tissue. Note that panels a–c use different y-axis scales. Bars are means ± SD of three biological replicates; letters compare time points within each gene (Tukey’s HSD, P < 0.05). (d) Fold change of each gene for each hormone and time (colour scale as in Figure 2e). (e, f) Correlation of log fold change between *PpMRE11* and *PpRAD50* (e) and between *PpMRE11* and *PpNBS1* (f) across the nine hormone × time conditions; r, Pearson correlation with 95% confidence interval; ρ, Spearman correlation; slope, linear regression. Reference gene: *ACTIN*.

### 3.7 Promoter cis-elements only partly reflect the expression responses

We annotated putative cis-acting elements in the 2 kb upstream regions with PLACE (Figure 4a). All three promoters contained ABA-responsive elements (WAACCA, YAACKG, CACATG), ABRE-like ACGTG motifs and cold-responsive elements (RYCGAC, CCGAC). Salicylic acid-related elements were abundant in the *PpMRE11* and *PpRAD50* promoters (19 and 18) but not in *PpNBS1* (6), and jasmonate-related elements were absent from *PpNBS1*, with 1 in *PpMRE11* and 2 in *PpRAD50* (Figure 4a). Cold-responsive elements were most numerous in *PpMRE11* (16), followed by *PpNBS1* (12) and *PpRAD50* (6), even though all three genes were induced similarly by cold. Across the seven categories that matched a treatment, the number of elements did not predict the size of the response (Spearman ρ = 0.19, 95% bootstrap CI [−0.36, 0.66], n = 21; Figure 4b). For example, drought-related elements were common although dehydration had little effect, and *PpMRE11* had the fewest oxidative-stress elements although *PpNBS1* was the strongest responder to methyl viologen.

**Figure 4.**
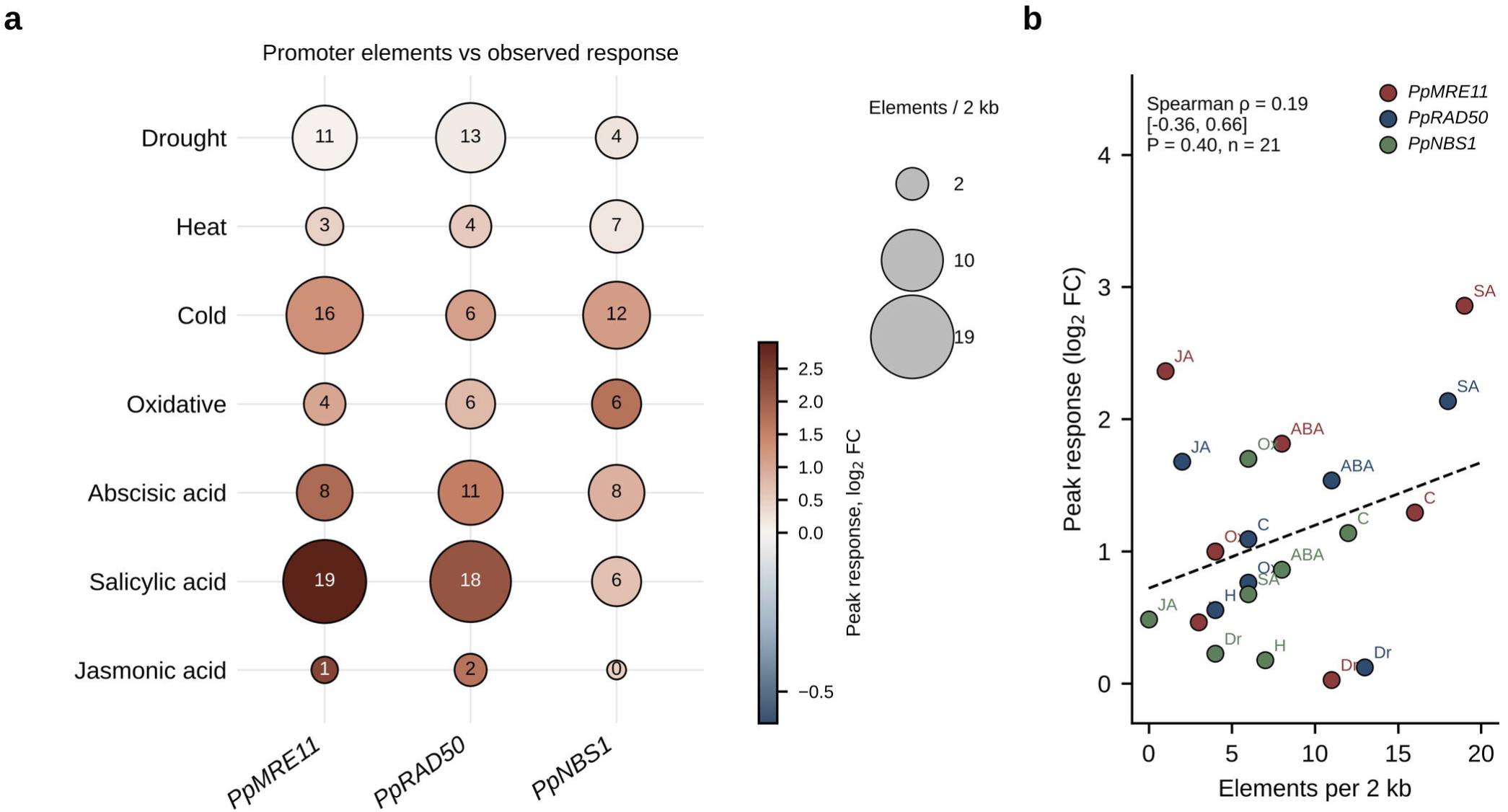
Promoter cis-elements only partly mirror the expression responses. (a) Number of putative cis-acting elements (PLACE, 2 kb upstream of the start codon) in each element category for each gene. Circle area is proportional to the element count (number inside each circle). Circle colour is the peak response of that gene to the matching treatment (log fold change, same scale as Figures 2e and 3d). Dashed circles, light-responsive elements, for which no treatment was tested. Matching categories: drought–dehydration, heat–heat, cold– cold, oxidative–methyl viologen, ABA–ABA, SA–SA, jasmonic acid–MeJA. (b) Peak response against element count for the 21 gene × category pairs (Dr, drought; H, heat; C, cold; Ox, oxidative; ABA; SA; JA); dashed line, linear fit; ρ, Spearman correlation with bootstrap 95% confidence interval.

Plotting the peak response of each gene to every treatment (Figure 5a) separates a shared core from gene-specific inputs. Zeocin, MMC and cold raised all three genes by similar amounts, so the ratio of *PpNBS1* to the other two was near zero. By contrast, salicylic acid, MeJA and ABA favoured *PpMRE11* and *PpRAD50*, and methyl viologen was the only treatment that favoured *PpNBS1*. This pattern is summarised as a working model in Figure 5b.

**Figure 5.**
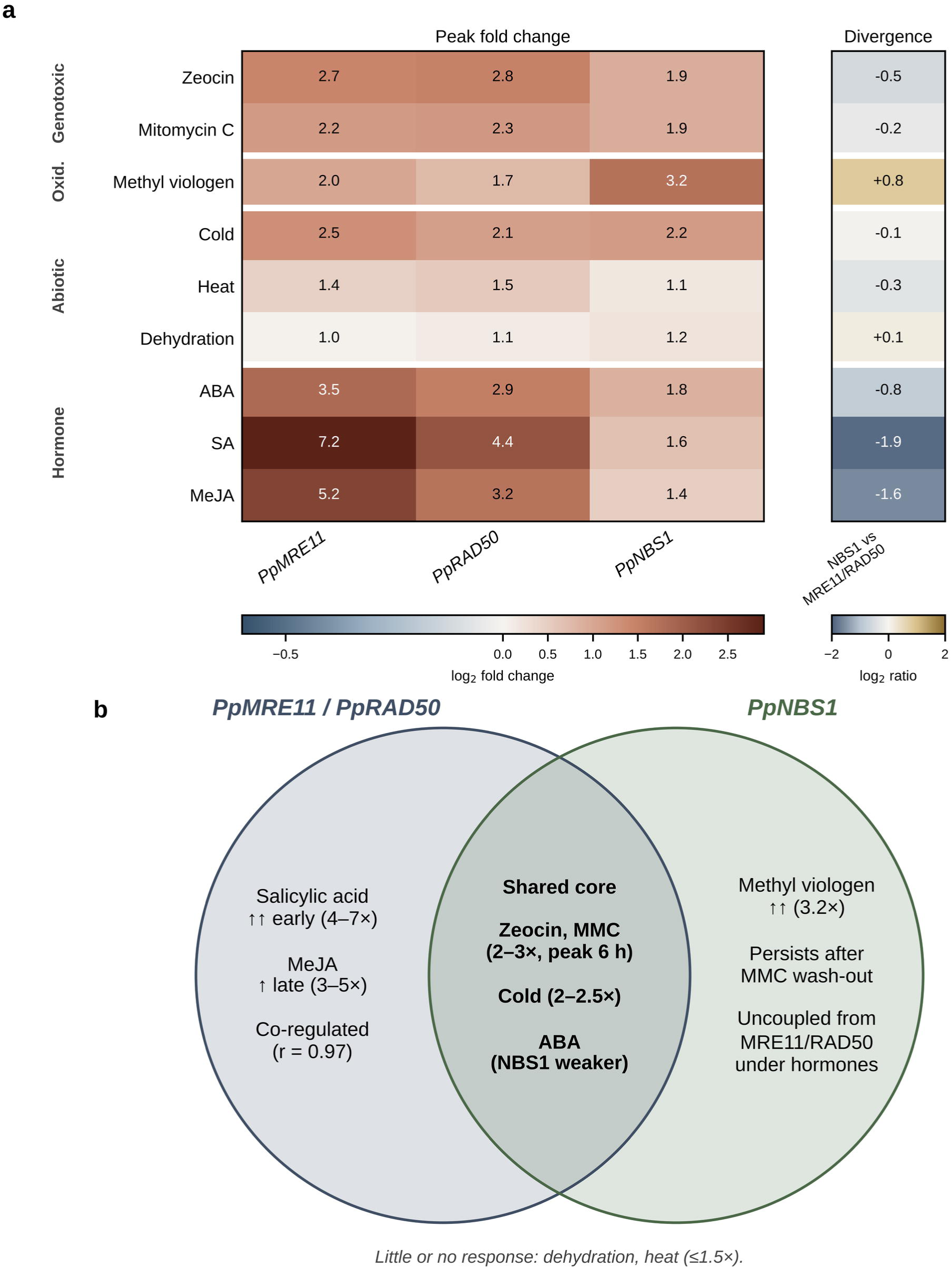
Summary of MRN gene responses and working model. (a) Peak fold change of each gene for each treatment, taken as the maximum mean value over the sampled time points (numbers in cells; colour, log fold change). The right column shows divergence, the log ratio of the *PpNBS1* peak to the mean of the *PpMRE11* and *PpRAD50* peaks (positive, *PpNBS1* higher; negative, *PpNBS1* lower); it is descriptive and carries no error estimate. (b) Working model based on the transcript data: all three genes share a core response to genotoxic stress, cold and ABA; *PpMRE11* and *PpRAD50* are co-regulated by salicylic acid and methyl jasmonate; *PpNBS1* is selectively strongest under oxidative stress and remains elevated after MMC removal. Dehydration and heat produced little or no response. The model is a hypothesis and has not been tested functionally.

## 4. Discussion

Our data show that the three MRN genes of *P. patens* respond together to DNA damage, but not to every other stress. They share a core response to zeocin, MMC and cold, while *PpNBS1* is selectively strongest under oxidative stress and *PpMRE11* and *PpRAD50* are selectively induced by salicylic acid and jasmonate. We discuss these patterns in turn and then place them in an evolutionary context.

### 4.1 A shared core response to DNA damage

Zeocin and MMC induced all three genes with the same time course, a peak at 6 h and a return towards baseline within about 24 h of removing the agent (Figures 1 and 2). The close correlation of the three expression profiles supports the view that, when DNA is damaged, the genes encoding the complex are induced as a unit, as would be expected for subunits that act in one assembly. The induction was modest (2–3-fold) but reproducible, and it was reversible, which fits a response that tracks the amount of damage rather than a one-way switch. In moss the transcriptional response to double-strand breaks depends mainly on ATR and only weakly on ATM (Martens et al., 2020), and the plant-specific regulator SOG1 controls many DNA repair and checkpoint genes after irradiation (Sakamoto et al., 2021). Whether the MRN genes are SOG1 or ATR targets is not known; testing this in the corresponding mutants would show whether the shared core runs through the canonical damage-signalling pathway.

Cold also raised all three genes to a similar extent. We did not measure DNA damage, so we cannot say whether this reflects cold-induced genome damage or a more general stress-induced increase in repair capacity. Dehydration and heat had little effect.

### 4.2 PpNBS1 is tuned to oxidative stress and persists after MMC

Methyl viologen was the one treatment that favoured *PpNBS1* over the other two genes, with a 3.1-fold induction at 24 h and an early rise that the other genes did not show (Figure 2d). *PpNBS1* transcripts also stayed 1.2-fold elevated 24 h after MMC removal, while *PpMRE11* and *PpRAD50* had returned to baseline. This agrees with our earlier work showing that PpNBS1 protects against oxidative damage and does so through its BRCT domain independently of the interaction with MRE11 (Das et al., 2022; Das et al., 2025). NBS1 is also the subunit that links the complex to the ATM checkpoint kinase (Lee & Paull, 2005; Williams et al., 2009), so the persistent expression after MMC could reflect a signalling role that outlasts repair. The expression data cannot distinguish these interpretations; they show only that *PpNBS1* has an input that its partners lack.

### 4.3 Hormone inputs to PpMRE11 and PpRAD50

Salicylic acid and methyl jasmonate induced *PpMRE11* and *PpRAD50* strongly (7.1- and 4.2-fold for salicylic acid; up to 5.2-fold for *PpMRE11* with MeJA), whereas *PpNBS1* did not respond, and across the hormone conditions the expression of *PpNBS1* was unrelated to that of *PpMRE11* (Figure 3). Salicylic acid is known to activate DNA damage responses and to potentiate immunity in plants (Yan et al., 2013), and rice *MRE11* is induced by salicylic acid and jasmonate (Hong et al., 2005), so a link between these hormones and the nuclease–ATPase core appears to be conserved at least between a moss and a monocot. ABA induced all three genes, consistent with a general role for genome maintenance during ABA-mediated stress adaptation (Kundu & Gantait, 2017), although the effect on *PpNBS1* was the weakest.

### 4.4 An evolutionary reading

MRE11 and RAD50 form a catalytic core that is conserved in all domains of life, whereas NBS1 is found only in eukaryotes, where it adds interaction surfaces for checkpoint signalling and for recruitment of the complex to breaks. The pattern we see, a shared core of regulation with a separate set of inputs to *PpNBS1*, is what one might expect if the ancient subunits and the eukaryote-specific subunit came to respond to different cues. We stress that this is an interpretation. Our evidence is a difference in transcript regulation in one species and does not show that the difference arose when NBS1 was acquired. A direct test would compare the expression of MRN orthologues across land plants, for example in another bryophyte and in an angiosperm, and ask whether the separation of *NBS1* from *MRE11* and *RAD50* is conserved. The finding that SOG1 operates in this moss (Sakamoto et al., 2021) means that the key regulators of plant DNA damage responses were present before vascular plants and could be tested in the same way.

### 4.5 Promoter architecture explains only part of the response

We previously interpreted the abundance of stress-related elements as evidence for co-regulation. The present analysis does not support that reading. The number of PLACE elements in the 2 kb upstream region did not predict the size of the response across conditions (Figure 4b), and several mismatches were clear. The pattern for salicylic acid and jasmonate-related elements, which are scarce in the *PpNBS1* promoter, is compatible with its lack of response, but that rests on few elements. PLACE is a curated list of short consensus motifs, many of which occur by chance in a 2 kb sequence, and counts by category blur the difference between functional sites and background matches. Promoter–reporter assays with mutated motifs, binding-site scans for specific factors such as SOG1, and comparison with a genome-wide background are needed to move from description to mechanism.

## 5. Conclusions

The MRN genes of *P. patens* share a core, reversible response to genotoxic stress and cold, and they diverge in the signals that act on individual components: oxidative stress on *PpNBS1*, and salicylic acid and jasmonate on *PpMRE11* and *PpRAD50*. We propose this as a working model (Figure 5b) that can be tested by examining SOG1 and ATR dependence, promoter function and conservation of the pattern across plant lineages.

## Acknowledgements

We gratefully acknowledge DST-FIST and UGC-CAS for providing instrumental facilities to the Department of Botany, University of Calcutta. Arup thanks the University Grants Commission of India for providing a research fellowship.

## Author contributions

Sudipta Ray supervised the research. Arup conducted most experiments, analysed the data, and prepared the manuscript. Both authors read and approved the final manuscript.

## Data availability

The datasets generated and analysed during the current study are available from the corresponding author on reasonable request.

## Declarations

### Ethical approval

Not applicable.

### Consent to participate and consent to publish

Not applicable.

