## Supplemental Data for "A shared DNA damage response but divergent hormone and oxidative stress regulation of the MRN complex genes in *Physcomitrium patens*"

**Supplementary information**

**Supplementary Table S1.** Composition of BCDAT medium (per 100 ml).

| **Stock solution** | **Ingredients** | **Amount for 100 ml BCDAT** |
| --- | --- | --- |
| Solution B | 100 mM MgSO₄·7H₂O | 1 ml |
| Solution C | 184 mM KH₂PO₄ (pH adjusted to 6.5 with 4 M KOH) | 1 ml |
| Solution D | 1 M KNO₃, 4.5 mM FeSO₄·7H₂O | 1 ml |
| Solution AT | 500 mM ammonium tartrate | 1 ml |
| CaCl₂ solution | CaCl₂·2H₂O (50 mM) | 2 ml |
| Hoagland’s A–Z trace elements (TES) | 0.22 mM CuSO₄·5H₂O; 10 mM H₃BO₃; 0.23 mM CoCl₂·6H₂O; 0.1 mM Na₂MoO₄·2H₂O; 0.19 mM ZnSO₄·7H₂O; 2 mM MnCl₂·4H₂O; 0.17 mM KI | 100 µl |
| Thiamine HCl | 1.5 µM | 1 ml |
| 4-Aminobenzoic acid | 1.84 µM | 1 ml |
| Nicotinic acid | 1.5 µM | 1 ml |

**Supplementary Table S2.** Primers used in this study.

| **Gene** | **Oligo 1 (5′–3′)** | **Oligo 2 (5′–3′)** |
| --- | --- | --- |
| *PpMRE11* | CAACCATGACGATCCAGCTG | TAGGCGCTCATCTCGAATGT |
| *PpRAD50* | GTCGACTTGATGCAGCAGAG | CAGCCTTAGAGCCGCTAGAT |
| *PpNBS1* | TCCGGTCCTAACTTCAAACG | TTTCCGACTCTTTGCGTCTT |
| *PpCAP-50* | AACCTACCTTTTCGGGTGCT | CCTTGACCACCACTCCAAGT |
| *PpACT* | GGAGAGGAAGTACAGTGTGTGGAT | ATTGATGGACCAGATTCATCGTACT |

**Supplementary Table S3.** Number of putative cis-acting elements in the 2 kb upstream regions, by functional category (PLACE database).

| **Element category** | **PpMRE11** | **PpRAD50** | **PpNBS1** |
| --- | --- | --- | --- |
| Drought | 11 | 13 | 4 |
| Heat | 3 | 4 | 7 |
| Cold | 16 | 6 | 12 |
| Light | 10 | 9 | 9 |
| Oxidative | 4 | 6 | 6 |
| Abscisic acid | 8 | 11 | 8 |
| Salicylic acid | 19 | 18 | 6 |
| Jasmonic acid | 1 | 2 | 0 |
